# Multi-parametric MRI encodes signals that predict spatial gene expression in the mouse brain

**DOI:** 10.64898/2026.12.14.773995

**Authors:** Banghua Xu, Yinzhu Jin, Nilasha Krishnamurthy, Faizah Kureshi, David B. Berry, Ina A. Stelzer, Marc Niethammer

**Affiliations:** Bioinformatics and Systems Biology, University of California San Diego, La Jolla, 92093, USA; Department of Neurological Surgery, University of California San Diego, La Jolla, 92093, USA; Halıcıoğlu Data Science Institute, University of California San Diego, La Jolla, 92093, USA; Department of Orthopaedic Surgery, University of California San Diego, La Jolla, 92093, USA; Department of Pathology, University of California San Diego, La Jolla, 92093, USA; Department of Computer Science and Engineering, University of California San Diego, La Jolla, 92093, USA

**Author notes:** Author to whom correspondence should be addressed. Marc Niethammer.

## Abstract

Spatial transcriptomics maps gene expression across intact tissue sections but requires destructive processing. Estimating these maps from magnetic resonance imaging (MRI) could provide non-invasive molecular information, yet direct spatial prediction remains largely untested. Here, we show that six population-averaged MRI contrasts predict spatial gene-expression maps in an adult male mouse brain aligned to a common anatomical coordinate framework. We trained 2.5D U-Nets on one hemisphere outside reserved coronal slabs and evaluated them on the reserved slabs of the opposite hemisphere, excluding both test slabs and their mirror counterparts from training. Across 20 MRI-associated genes, a five-network ensemble achieved mean Pearson *r* = 0.757 (mean *R*^2^ = 0.568); across all 500 measured genes, single-gene networks achieved mean *r* = 0.473 (mean *R*^2^ = 0.222), substantially outperforming linear baselines with local texture features. Benchmarking against a fine anatomical region-mean reference showed that while regional anatomy accounts for much gray-matter accuracy, MRI adds continuous within-tract signal across white-matter-associated genes. These findings establish a proof of concept for extending MRI–transcriptomic analysis from spatial correlations to explicit gene-expression prediction.

## Introduction

Spatial transcriptomics measures gene expression in intact tissue sections, revealing the molecular organization of organs like the brain at single-cell resolution. Applied across the adult mouse brain, it maps the spatial distribution of transcriptomically defined cell types^1^. However, these measurements require destructive tissue sectioning and therefore cannot be repeated in the same living animal. Magnetic resonance imaging (MRI) sits at the other end of this trade-off. It can image the intact brain in three dimensions and follow changes in living animals over time, with contrasts reflecting tissue properties such as water diffusion and macromolecular content. Predicting gene expression from these contrasts could extend molecular mapping to brains that are not available for destructive tissue analysis, enabling longitudinal measurement on the same animal which may eventually extend to a potential application in human brains.

Image-based prediction of molecular properties has been widely explored in oncology. Radiogenomic studies have used multimodal imaging to predict glioma molecular subtypes^2^, while models trained on hematoxylin and eosin (H&E) images have predicted breast tumor estrogen receptor status and intrinsic subtypes^3^. These studies predict a single molecular label for each tumor. More recently, methods that combine H&E images with spatial transcriptomics have predicted the expression of hundreds of genes at spatially resolved locations within tissue sections^4–8^. This progression from one label per tumor to expression maps within the tissue suggests that images can capture molecular variation within tissue. However, these histology-based approaches still require excised and stained tissue. This requirement is especially restrictive for studies of the living brain, where repeated tissue sampling is not feasible when tracking disease progression.

Predicting gene expression from MRI contrasts is plausible because both reflect regional differences in brain tissue composition. In the adult mouse brain, gene-expression similarities delineate established anatomical divisions^9^, and spatial transcriptomics further reveals how distinct cell types are distributed across these regions^1^. Correlational studies have linked MRI contrasts to these regional expression patterns: across the human cortex, magnetization transfer covaries with pyramidal-cell gene expression, while its adolescent change covaries with oligodendrocyte gene expression^10^. More direct evidence comes from co-registered diffusion MRI and spatial transcriptomics acquired in the same mouse brains, which linked fractional anisotropy to myelination and oligodendrocytes, and diffusivity to neurons, in the normal brain^11^. At the cell-type level, recent work combining diffusion MRI with light-sheet microscopy has mapped neuronal populations defined by spatial transcriptomics^12^. Here, we instead ask how well MRI alone, without microscopy, predicts the expression of individual genes when evaluated against measured expression in tissue withheld from training. We expect predictability to vary across genes, because not all molecular differences produce tissue or anatomical variations detectable by MRI.

To investigate this question, we combine public MRI and spatial gene-expression datasets through a common anatomical reference. The expression data come from the Allen Brain Cell Atlas and comprise multiplexed error-robust fluorescence in-situ hybridization (MERFISH) measurements of 500 genes in one adult male mouse brain^1^. Six population-averaged MRI contrasts come from postnatal day 56 (P56) templates of the Developmental Mouse Brain Common Coordinate Framework (DevCCF)^13^. We align these datasets through the Allen Mouse Brain Common Coordinate Framework, version 3 (CCFv3)^14^, to construct corresponding MRI and gene-expression maps (Fig. 1). Because this alignment pairs population-averaged MRI with expression measured in a different animal, this study provides a proof of concept for predicting gene-expression maps from MRI within a shared anatomical framework.

**Fig. 1.**
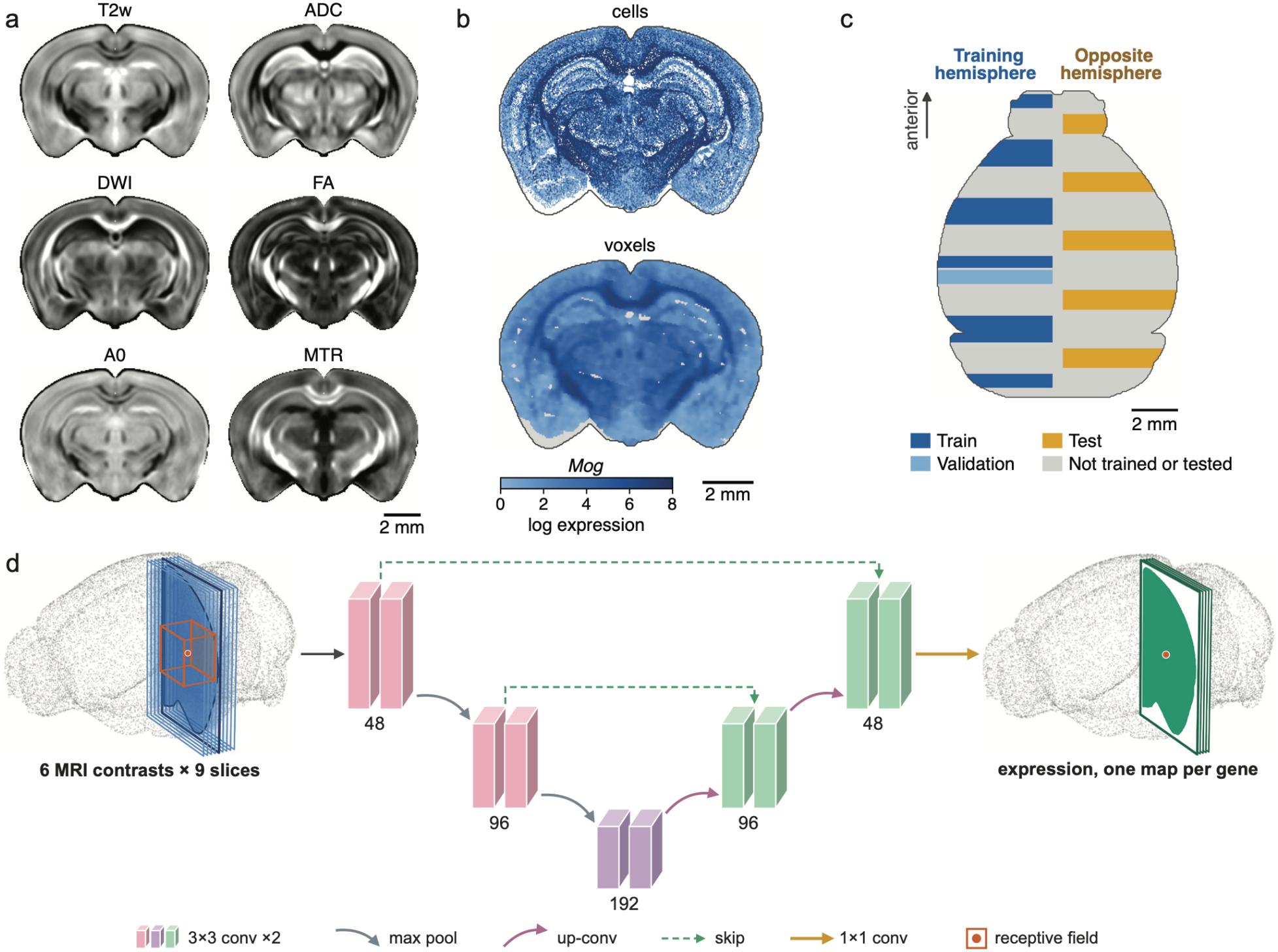
Study design. **a**, Six MRI contrasts registered to CCFv3 in a coronal slice 7.5 mm from its anterior edge (left to right, top to bottom): T2-weighted intensity (T2w), apparent diffusion coefficient (ADC), diffusion-weighted imaging (DWI), fractional anisotropy (FA), non-diffusion-weighted baseline (A0), and magnetization transfer ratio (MTR) templates from the postnatal day 56 (P56) DevCCF release. **b**, *Mog* expression measured by MERFISH in one adult male mouse brain, in the section closest to **a**: single cells (top) and the smoothed 50 µm voxels used as prediction targets (bottom; gray, voxels below the one-cell threshold), on a shared color scale of natural log(1 + counts per 10,000). **c**, Data split viewed from above (anterior up), shown for one fold; roles are mirrored in the reciprocal fold. In both hemispheres, the middle third (0.85 mm) of each of five anterior–posterior blocks is held out. Training uses the remaining slices of the training hemisphere (dark blue), except 12 validation slices reserved for early stopping (light blue). The test set comprises the held-out slabs of the opposite hemisphere (gold), sharing neither hemisphere nor anterior–posterior position with the training data. Gray, excluded from training and testing (flanking buffers, validation gap, midline band, and non-test slices). **d**, The 2.5D U-Net maps six MRI contrasts across nine adjacent coronal slices to gene-expression maps for the central slice (one map per gene); numbers indicate feature channels. Through the convolutions, each predicted voxel depends on a 2.2 × 2.2 mm in-plane patch. Five U-Nets trained with different random seeds are averaged. Coronal views (**a, b**): dorsal up, animal’s left on the left. Scale bars, 2 mm (**a**–**c**).

Using these aligned datasets, we train 2.5D U-Nets to predict gene expression at each voxel in a coronal slice from MRI of that slice and its neighbors. We first apply a 2.5D U-Net ensemble to predict the expression maps for the 20 genes most strongly correlated with MRI, ranked by maximum absolute voxel-wise correlation across the six contrasts in both hemispheres. We then extend the analysis to all 500 measured genes, comparing a joint ensemble with networks trained separately for each gene. Models are trained on one hemisphere with selected coronal slabs held out and evaluated on the corresponding slabs in the opposite hemisphere, repeating the evaluation in both directions^15^. Prediction performance is assessed per gene using Pearson correlation and the coefficient of determination between predicted and measured expression, benchmarked against ridge regression with local texture features and an MRI-free anatomical region-mean reference.

Together, our results establish a proof of concept for extending MRI-transcriptomic analysis from spatial correlations to explicit gene-expression prediction within a shared anatomical framework. We show that 2.5D U-Nets substantially outperform linear baselines with local texture features on both a selected 20-gene panel and the full 500-gene MERFISH panel, and that local MRI neighborhoods carry most of the predictive signal. Finally, by benchmarking MRI predictions against an anatomical region-mean reference, we characterize how predictability varies across genes and show that MRI’s added predictive value is concentrated in white-matter-associated genes.

## Results

To test whether multi-parametric MRI predicts spatial gene expression in unseen brain tissue, we trained deep neural networks on one hemisphere outside reserved coronal slabs and evaluated them on the reserved slabs of the opposite hemisphere. We organized our evaluation around four questions: how accurately MRI predicts a panel of MRI-associated genes, how much spatial context predictions require, how broadly predictability extends across all 500 measured genes, and where MRI adds molecular information beyond a fine anatomical atlas.

### Study design and cross-hemisphere evaluation

We aligned six population-averaged postnatal day 56 (P56) MRI contrasts (T2w, ADC, DWI, FA, MTR, and A0) from DevCCF with MERFISH spatial expression maps of 500 genes from one adult male mouse brain in the Allen CCFv3 coordinate space at 50 µm resolution (Fig. 1a,b; Methods).

To prevent models from copying expression from mirrored or adjacent tissue, we held out five coronal slabs along the anterior–posterior axis in both hemispheres, separated from training slices by spatial buffers and a midline exclusion zone (Fig. 1c; Methods). Models trained on one hemisphere were evaluated exclusively on the held-out slabs of the opposite hemisphere, pooling predictions across both reciprocal directions.

We first evaluated a panel of the 20 genes most strongly correlated with MRI, comprising 12 white-matter-associated genes (positively correlated with MTR or FA) and 8 gray-matter-associated genes (positively correlated with T2w or negatively with FA), before extending the analysis to all 500 measured genes (Table 1; Supplementary Table S1; Methods). Across both gene sets, we compared ensembles of 2.5D U-Nets taking nine adjacent coronal MRI slices (Fig. 1d) against linear ridge-regression baselines (with and without local texture features) and MRI-free anatomical references that assign each voxel the mean training expression of its CCFv3 structure (Table 2).

**Table 1.**
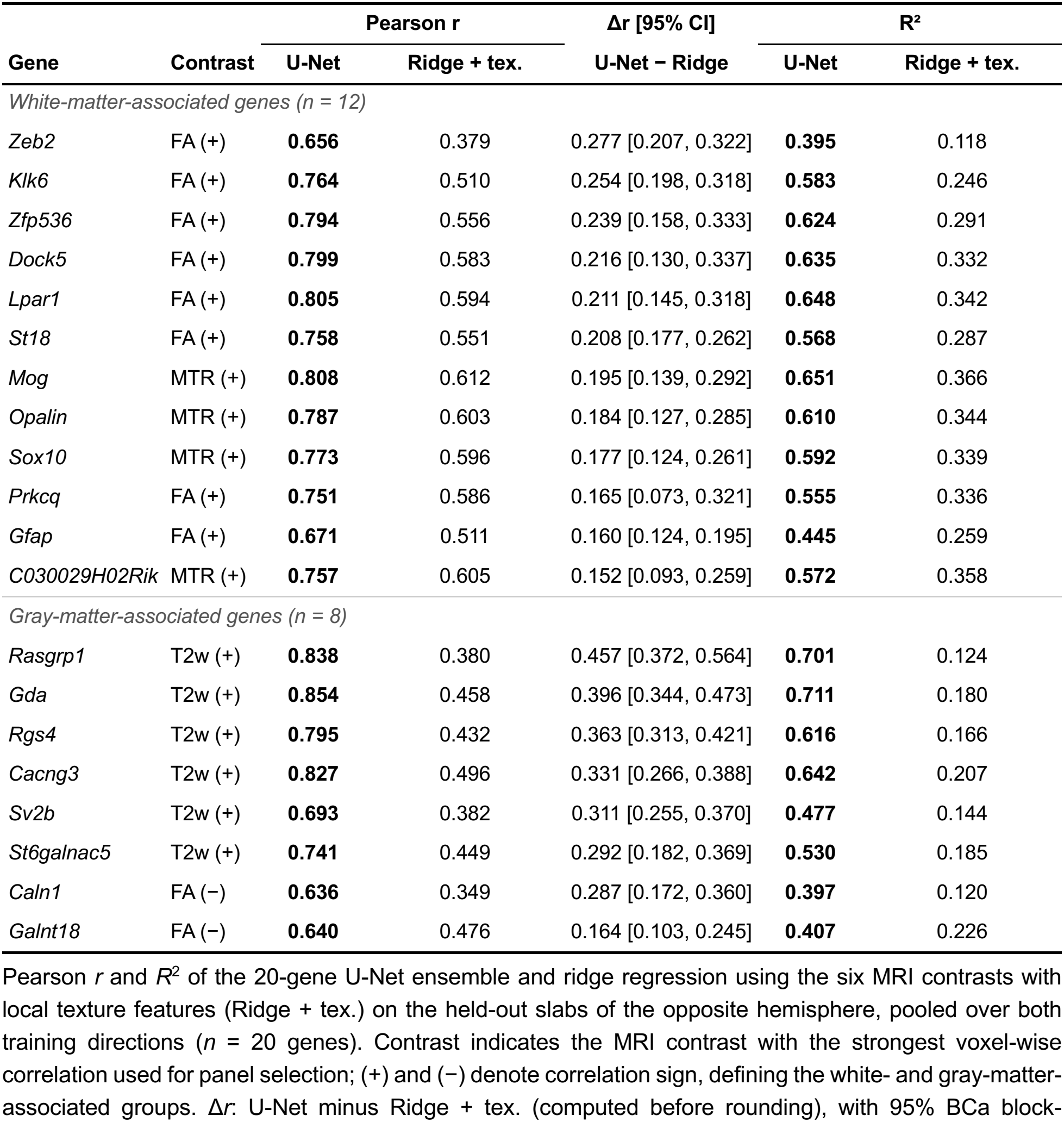
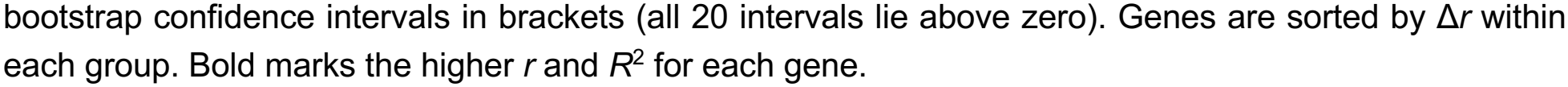
Per-gene accuracy of the U-Net ensemble and ridge regression with texture features on the test set.

**Table 2.** Summary of test-set prediction accuracy across models and anatomical references.

|  | **20-gene panel** |  | **All 500 genes** |  |
| **Model** | **r [95% CI]** | **R<sup>2</sup> [95% CI]** | **r [95% CI]** | **R<sup>2</sup> [95% CI]** |
|---|---|---|---|---|
| *MRI-based models* |  |  |  |  |
| Joint U-Net ensemble (5 seeds)<sup>a</sup> | **0.757 [0.745, 0.769]** | **0.568 [0.557, 0.582]** | 0.438 [0.398, 0.469] | 0.174 [0.163, 0.183] |
| Joint U-Net (1 seed, seed 0)<sup>a</sup> | 0.734 [0.713, 0.757] | 0.538 [0.514, 0.571] | 0.385 [0.370, 0.400] | 0.139 [0.133, 0.148] |
| Single-gene U-Nets (1 seed, seed 0) | 0.722 [0.689, 0.747] | 0.520 [0.475, 0.557] | **0.473 [0.431, 0.503]** | **0.222 [0.187, 0.244]** |
| Ridge + texture | 0.505 [0.428, 0.541] | 0.249 [0.096, 0.286] | 0.257 [0.248, 0.265] | 0.054 [0.045, 0.062] |
| Ridge (6 contrasts only) | 0.436 [0.360, 0.480] | 0.181 [0.023, 0.220] | 0.190 [0.165, 0.203] | 0.024 [0.009, 0.034] |
| *MRI-free anatomical references* |  |  |  |  |
| Region mean, fine (670 structures) | 0.735 [0.724, 0.745] | 0.536 [0.524, 0.551] | 0.584 [0.570, 0.599] | 0.323 [0.305, 0.342] |
| Region mean, coarse (15 divisions) | 0.692 [0.677, 0.706] | 0.479 [0.463, 0.498] | 0.520 [0.488, 0.538] | 0.278 [0.254, 0.298] |

Mean per-gene Pearson *r* and *R*<sup>2</sup> across all 317,786 test voxels (the 10 held-out slabs pooled across both training directions), with 95% BCa block-bootstrap confidence intervals in brackets, for the *n* = 20 panel genes and all *n* = 500 measured genes. Bold marks the highest accuracy among MRI-based models in each column. <sup>a</sup>Trained jointly on the 20 panel genes for the 20-gene columns and jointly on all 500 genes for the 500-gene columns.

### Non-linear models accurately predict MRI-associated genes in unseen tissue

On the 20-gene panel, the five-network 2.5D U-Net ensemble accurately reconstructed spatial expression patterns across the held-out slabs in both training directions, achieving a mean Pearson *r* = 0.757 (mean *R*^2^ = 0.568; Fig. 2, Table 2). Predicted maps captured major cortical, subcortical, and fiber-tract expression gradients across all 20 genes, ranging from *Caln1* (*r* = 0.636) to *Gda* (*r* = 0.854) (Fig. 2a,b, Table 1, Supplementary Fig. S1). By contrast, linear ridge regression reached only mean *r* = 0.505 even with local texture features, and the U-Net ensemble outperformed both linear baselines on every gene (Tables 1 and 2), showing that non-linear spatial modeling is essential for mapping MRI contrasts to gene expression.

**Fig. 2.**
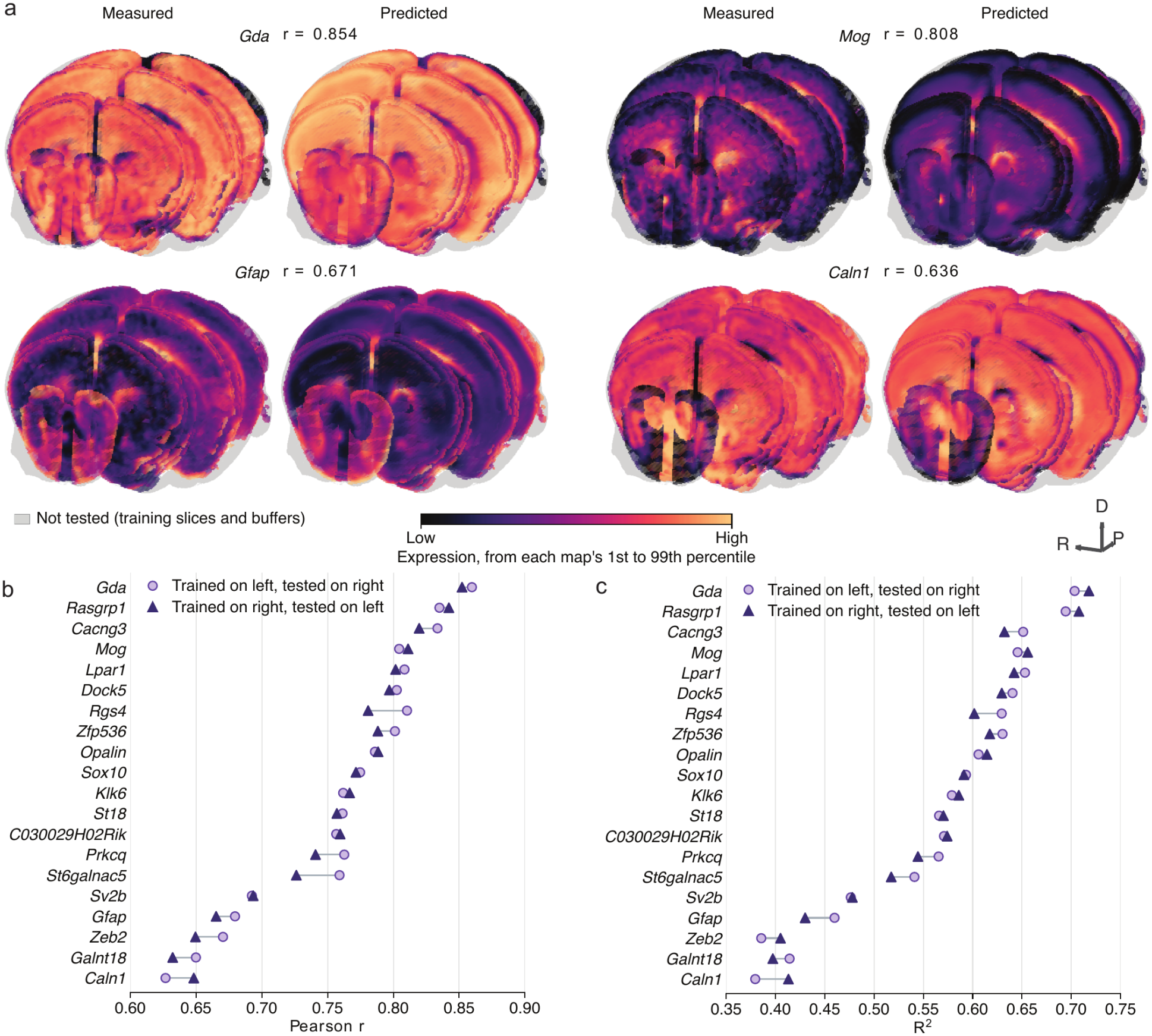
Prediction of the 20-gene panel from MRI on the test set. Expression on the five held-out coronal slabs of each hemisphere is predicted from the six MRI contrasts by the five-seed U-Net ensemble trained on the opposite hemisphere. **a**, Measured and predicted expression of *Gda, Mog, Gfap*, and *Caln1* across all test voxels, viewed obliquely from an anterior–dorsal–right perspective; held-out slabs appear as five coronal blocks per hemisphere (gray, non-test slices and buffers). Colors span each map’s own 1st to 99th percentile to compare spatial patterns (*R*^2^ in **c** evaluates unrescaled amplitudes). Values show Pearson *r*, pooled over both training directions. D, dorsal; P, posterior; R, right. **b**, Per-gene Pearson *r* across the *n* = 20 panel genes for each training direction (circles, trained on left and tested on right; triangles, trained on right and tested on left), ordered by their mean. **c**, *R*^2^ for the same genes and training directions, ordered as in **b**.

### Local millimeter-scale MRI neighborhoods drive prediction

Because atlas-aligned MRI reflects both local tissue microstructure and broader anatomical position, we tested how much in-plane spatial context prediction requires by training U-Nets on square input windows spanning 0.4 to 6.2 mm (Fig. 3a; Methods). Accuracy rose steeply as the receptive field expanded up to the 2.2 mm reach of the main U-Net (from mean *r* = 0.566 at 0.4 mm to 0.717 at 2.2 mm), whereas widening the window nearly threefold further to 6.2 mm yielded much smaller additional gains (*r* = 0.758; Fig. 3b). Expanding local context improved both gene groups and progressively narrowed the initial advantage of white-matter- over gray-matter-associated genes (Fig. 3b), indicating that local millimeter-scale MRI neighborhoods carry most of the predictive signal.

**Fig. 3.**
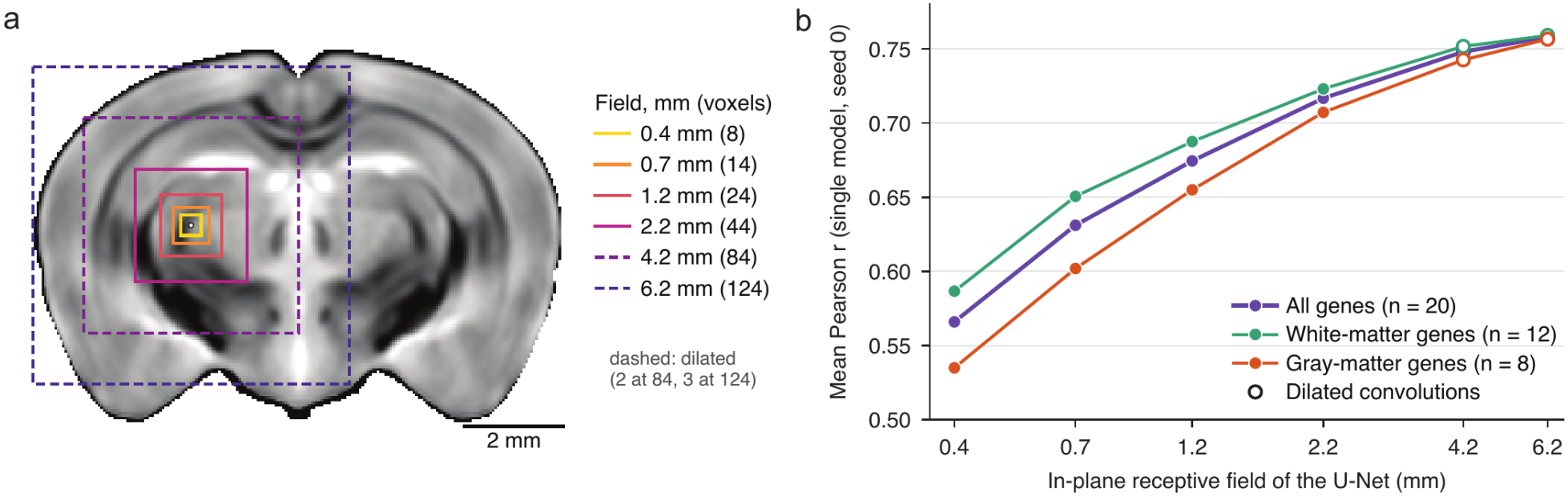
Prediction improves with the in-plane receptive field of the U-Net. Twenty-gene U-Nets were trained on square input windows with in-plane receptive fields from 0.4 to 6.2 mm, predicting each test voxel from a window centered on it (Methods). **a**, The six receptive fields drawn to scale on the T2-weighted contrast in a coronal slice 7.5 mm from the anterior edge of the atlas, centered on one voxel. The 2.2 mm field matches the convolutional reach of the main U-Net; the 4.2 and 6.2 mm fields (dashed) use dilated convolutions with dilation rates 2 and 3, respectively. Scale bar, 2 mm. **b**, Mean test Pearson *r*, pooled over both training hemispheres, plotted against receptive field width (logarithmic axis) for single networks (seed 0; open circles, dilated convolutions) across all 20 panel genes and within the white-matter- (*n* = 12) and gray-matter-associated (*n* = 8) groups.

### Single-gene networks extend prediction across the 500-gene panel

Extending prediction to all 500 measured genes revealed a clear trade-off between multi-task and single-gene training. Whereas joint training was slightly beneficial on the related 20-gene panel, sharing one network across all 500 diverse genes reduced accuracy compared with training separate single-gene U-Nets, which achieved higher mean correlation (*r* = 0.473, outperforming both the seed-matched joint network at 0.385 and the five-network joint ensemble at 0.438; Fig. 4a, Table 2). Thus, competition for model capacity across hundreds of heterogeneous spatial patterns underestimates how well MRI predicts individual genes.

**Fig. 4.**
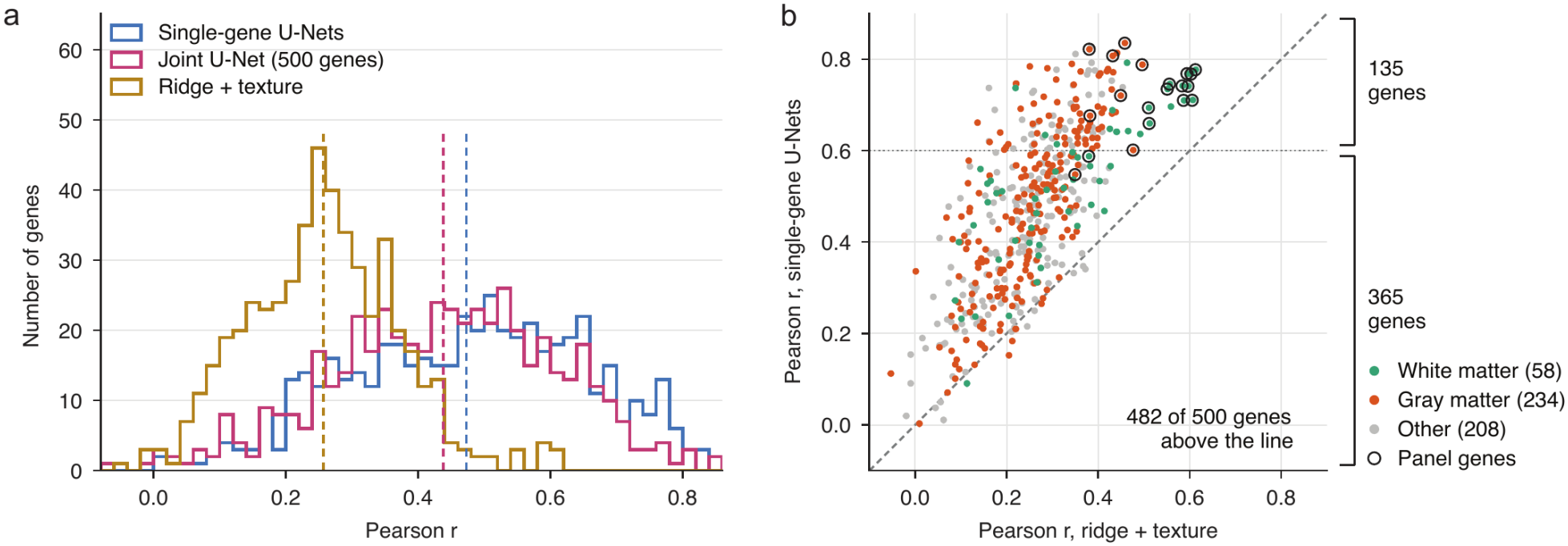
Prediction from MRI across all 500 measured genes. Per-gene test Pearson *r*, pooled over both training hemispheres, for single-gene U-Nets (one network per gene, seed 0), the joint 500-gene U-Net ensemble (five seeds), and ridge regression with local texture features. **a**, Distributions of per-gene *r* (*n* = 500 genes; bin width 0.02); dashed vertical lines mark the respective means (0.473, 0.438, and 0.257). **b**, Per-gene *r* of single-gene U-Nets versus ridge + texture, colored by strongest MRI correlation (white-matter-associated, positive with MTR or FA, *n* = 58; gray-matter-associated, positive with T2w or negative with FA, *n* = 234; other, *n* = 208; Methods), with the 20 panel genes circled. The diagonal dashed line marks equal *r* (482 of 500 genes above the line); the horizontal dotted line marks *r* = 0.6 (135 genes above, 365 below).

Across the 500 single-gene U-Nets, test correlations were positive for every gene and exceeded linear texture baselines for 482 of 500 genes (mean *r* = 0.473 versus 0.257; Fig. 4b, Table 2), with 135 genes exceeding *r* = 0.6 and 50 genes exceeding *r* = 0.7. Outside the 20-gene panel, strongly predicted genes included regionally structured neuronal and glial transcripts such as *Lhx1, Ptk2b, Agt, Meis1*, and *Drd1*, whereas poorly predicted genes (30 genes below *r* = 0.2, such as *Lhx8* and *Slc6a3*) included focal neurochemical markers whose expression boundaries carry little conventional MRI contrast.

### MRI captures within-tract white-matter variation beyond a fine anatomical atlas

CCFv3 condenses multimodal anatomical knowledge into structures^14^ that gene expression and cell types largely follow^1,9^. To test whether MRI predictions merely reflect anatomical region identity or capture additional microstructural variation, we benchmarked the U-Nets against an MRI-free anatomical reference that assigns each test voxel the mean training expression of its fine CCFv3 structure (670 structures; Table 2, Methods).

On the 20-gene panel, the U-Net ensemble matched the fine anatomical reference overall (mean *r* = 0.757 versus 0.735 ; Table 2) while revealing a sharp divergence between tissue compartments: MRI outperformed the fine atlas on all 12 white-matter-associated genes, whereas the atlas was more accurate on 7 of the 8 gray-matter-associated genes (Fig. 5a; consistent across training lengths, Supplementary Table S2). Across all 500 genes, the fine atlas was more accurate overall (mean *r* = 0.584 versus 0.473, with a smaller deficit on white- than gray-matter-associated genes, *Δr* = −0.082 versus −0.121), although single-gene U-Nets still exceeded the fine atlas for 41 genes and the 20-gene U-Net surpassed a coarse 15-division atlas (Fig. 5b, Table 2).

**Fig. 5.**
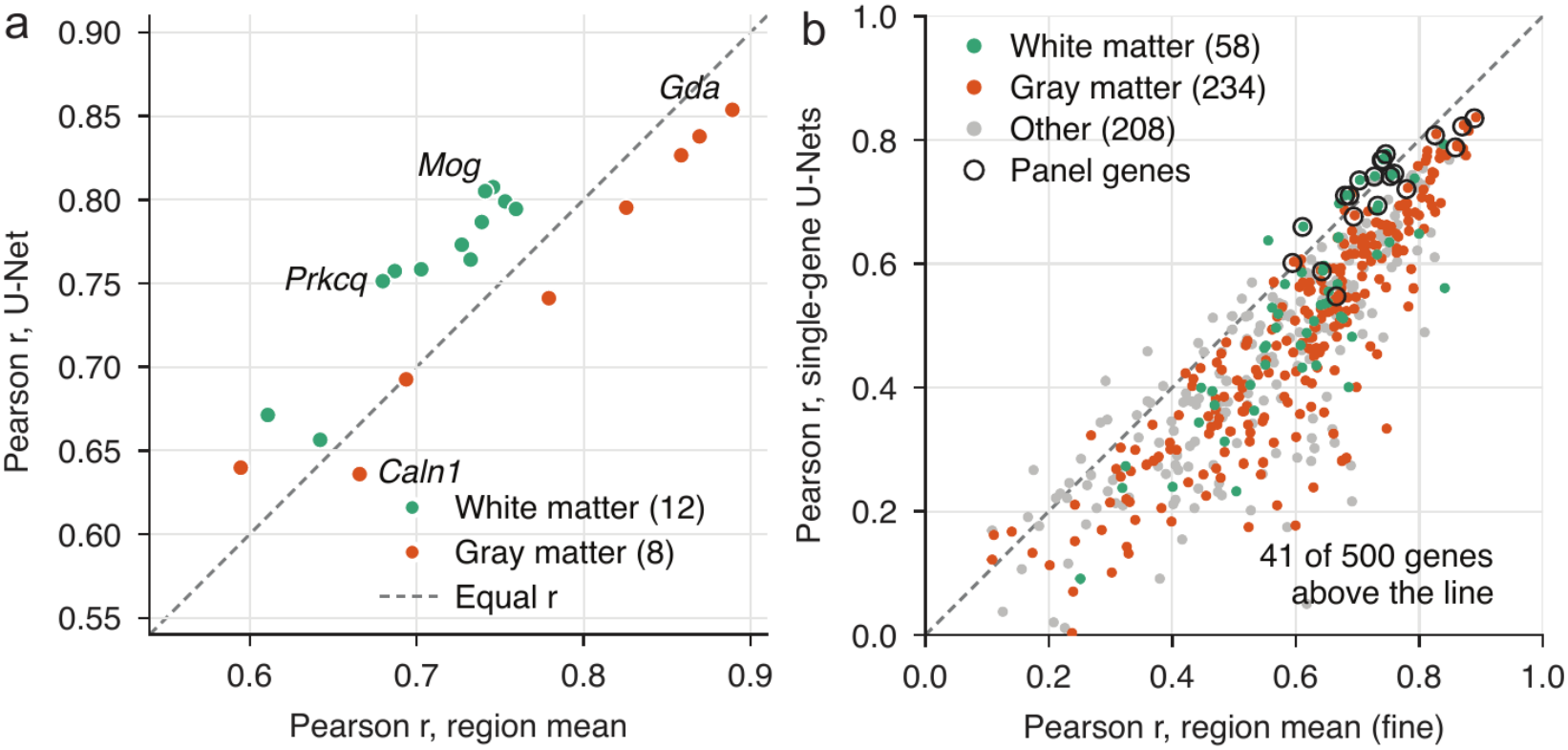
MRI-based prediction compared with anatomical region identity. The region-mean reference predicts each test voxel from the mean training expression of its fine CCFv3 structure (670 structures), without using MRI (Methods). Values show per-gene test Pearson *r*, pooled over both training hemispheres; dashed diagonals mark equal *r*. **a**, Twenty-gene U-Net ensemble versus the fine region mean on the 20-gene panel, grouped as white-matter- (*n* = 12) or gray-matter-associated (*n* = 8); U-Net minus region-mean Δ*r* averaged +0.050 [95% CI 0.023, 0.068] across white-matter genes and −0.019 [−0.043, 0.007] across gray-matter genes. **b**, Single-gene U-Nets (seed 0) versus the fine region mean across all *n* = 500 genes, colored by MRI-correlation group as in Fig. 4b with the 20 panel genes circled; U-Nets achieved higher *r* for 41 of 500 genes.

Crucially, because a region-mean reference assigns a single constant value to each anatomical structure, it is blind to expression gradients within structures. Within CCFv3 fiber tracts—which are subdivided into only 58 structures (31,698 test voxels)—the U-Net ensemble substantially outperformed the fine region mean across both gene groups (mean *Δr* = +0.212, 95% CI 0.144– 0.324 on white-matter-associated genes; *Δr* = +0.125, 95% CI 0.065–0.184 on gray-matter-associated genes). Moreover, after subtracting each fine structure’s mean expression, U-Net predictions still correlated strongly with measured within-structure variation across all 12 white-matter-associated genes (mean within-structure *r* = 0.483, 95% CI 0.419–0.536), capturing continuous molecular gradients inside major tracts including subcortical white matter, the optic radiation, cerebellar arbor vitae, and the corpus callosum.

## Discussion

Multi-parametric MRI predicted spatial gene-expression maps in tissue the models had never seen. In held-out slabs of the opposite hemisphere, a 2.5D U-Net ensemble achieved mean *r* = 0.757 for 20 genes selected for their correlation with MRI. Across all 500 measured genes, single-gene U-Nets reached mean *r* = 0.473 and a joint ensemble reached 0.438, with predictability varying widely across genes. In both panels, the U-Nets substantially outperformed ridge regression with local texture features on the same six contrasts, indicating that the mapping from MRI to gene expression cannot be captured by linear combinations of local voxel features alone. Together, these results provide a proof of concept for predicting spatial expression maps from MRI.

The effect of joint prediction depended on the gene set. Predicting the selected 20 genes jointly was slightly more accurate than training single-gene U-Nets, whereas the reverse held across all 500 genes. Shared spatial patterns among the 20 MRI-associated genes may support joint learning, while the broader diversity of expression patterns across 500 genes likely introduces competition for model capacity. Future work could address this trade-off by scaling network capacity or grouping genes with shared spatial patterns for multi-task training.

The region mean was more accurate than the U-Nets for most genes. Because it uses measured expression within each fine CCFv3 structure, it sets a stronger anatomical benchmark than providing the CCFv3 template image as an anatomical input^12^. On the 20-gene panel, however, the U-Net ensemble matched the region mean without using atlas labels, outperforming it on all 12 white-matter-associated genes but only one of the eight gray-matter-associated genes; across all 500 genes, the U-Net deficit was also smaller for white-matter-associated genes. The identities of these white-matter-associated genes align with the tissue properties that MRI contrasts are expected to reflect, including several genes involved in myelinating oligodendrocytes or oligodendrocyte differentiation (*Mog, Opalin, Sox10, Lpar1, Klk6*, and *Zfp536*). The MTR associations match MTR’s known sensitivity to macromolecular and myelin content^16^, and the FA associations agree with previously reported links between FA, myelination, and oligodendrocytes^11^. In contrast, genes associated with T2w or negatively with FA were mostly neuronally expressed with strong regional gray-matter patterns, and focal neurochemical markers lacking distinct MRI contrast—such as dopaminergic marker *Slc6a3* (U-Net *r* = 0.051 versus region-mean *r* = 0.616)—were captured far better by atlas boundaries. This asymmetry indicates that prediction of many gray-matter genes largely reflects shared regional anatomy, whereas MRI provides genuine microstructural signal for oligodendrocyte- and myelin-related genes, especially as CCFv3 subdivides white matter less finely than gray matter^14^, where our within-structure analysis confirmed that the U-Net tracks continuous expression gradients inside individual fiber tracts (mean within-structure *r* = 0.483) that a region mean cannot capture. These associations do not imply that individual gene products directly determine MRI contrast, because both MRI and gene expression covary with cell-type composition and tissue organization.

Since MRI also encodes anatomical position, we asked how much spatial context around a voxel prediction requires. In our receptive-field ablation, most of the accuracy gain occurred as the input window expanded from sub-millimeter patches up to ∼2.2 mm, with much smaller gains beyond that scale (Fig. 3b). Thus, predictive accuracy did not require access to the full coronal section, indicating that local MRI features carry the bulk of the signal. Wider fields still yielded modest gains—particularly for gray-matter-associated genes—likely reflecting broader positional context and larger anatomical structures once windows span more than half a coronal section.

Several limitations of this study should be considered. First, our evaluation tests prediction at withheld spatial locations rather than in new animals: expression was measured in a single mouse, whereas the MRI inputs came from population-averaged templates of other animals. Although holding out slabs in both hemispheres prevents direct copying from mirrored training locations, the training and test data still share a common anatomical framework. Evaluating generalization across individuals will require paired MRI and spatial transcriptomics data with entire animals held out for testing. Second, predictions represent gene expression aggregated and smoothed within 50 µm voxels rather than in individual cells. Because MRI does not resolve single cells, accurate voxel-level prediction does not imply that expression can be recovered at cellular resolution; achieving that would require finer imaging information or additional constraints, validated against cell-level measurements. Third, because all neural networks were trained using all six MRI contrasts jointly, systematic contrast-ablation studies will be needed to quantify the unique predictive contribution of individual MRI modalities beyond their univariate correlations.

Predicting spatial gene expression from MRI parallels histology-based approaches using H&E images. ST-Net reported a mean correlation of 0.33 across 234 genes in an external breast cancer dataset^4^, and in a benchmark of 11 histology-based methods, the top-performing model reached mean correlations of 0.45 and 0.47 for highly variable and spatially variable genes in kidney tissue^17^. Our full-panel correlations (mean *r* = 0.438 − 0.473) fall in a similar range, although the datasets, gene sets, and validation designs differ too substantially for a direct comparison. Unlike histology, however, MRI can image the intact brain repeatedly, making it a compelling modality to develop for non-invasive spatial molecular mapping.

The next step is to test whether MRI predicts molecular differences between animals rather than only the spatial organization they share. Same-brain MRI and spatial transcriptomics have already been combined to investigate the molecular basis of diffusion contrast^11^. Extending such paired datasets across multiple animals would allow entire individuals to be held out during evaluation and would test whether MRI captures departures from typical regional expression.

Longitudinal applications will also require validation with in vivo MRI followed by tissue measurements, including in disease models. If these relationships hold across individuals and conditions, MRI-based expression prediction could enable non-invasive tracking of molecular changes during disease progression.

## Methods

### Data and preprocessing

MRI data came from the P56 release of the DevCCF^13^, comprising population-averaged templates built from ex vivo scans and distributed at 50 µm isotropic resolution. The source animals were C57BL/6J mice or transgenic mice on a C57BL/6J background. We used the T2w, ADC, DWI, FA, MTR, and A0 templates. Gene-expression data came from the MERFISH dataset of the Allen Brain Cell Atlas^1^, consisting of 500 genes measured across 59 coronal sections from one adult male C57BL/6J mouse (specimen C57BL6J-638850), of which 53 sections have CCFv3 coordinates^14^ for their cells. Thus, the MRI and expression datasets shared a C57BL/6J genetic background. All analyses used publicly available datasets previously collected under institutional animal care approval as reported in the original studies; no new animal procedures were performed.

All data were placed on the CCFv3 grid at 50 µm resolution (228 × 160 × 264 voxels). To map the MRI into CCFv3, we registered the native CCFv3 average template (25 µm) to its P56-space counterpart provided in the DevCCF release (20 µm) using ANTs^18^ (antsRegistrationSyN: rigid, affine, and symmetric diffeomorphic stages^19^), and applied the resulting transform to the six MRI contrasts using linear interpolation (brain Dice coefficient 0.984 and 88.8% anatomical label agreement with DevCCF’s reference alignment). Cells across the 53 CCFv3-registered MERFISH sections were assigned to the voxel containing their CCFv3 coordinates, and cells outside the brain (CCFv3 annotation 0) were discarded, retaining 3,649,474 brain cells. Within each voxel, raw counts were summed across cells, normalized to 10,000 counts, and log-transformed. Because the MERFISH sections are thin and spaced approximately 180 µm apart, voxel cell counts vary and some voxels contain no cells, making raw single-voxel expression noisy. Maps were therefore smoothed by normalized convolution with a Gaussian kernel (*σ* = 1.5 voxels in the coronal plane and 0.5 voxels along the anterior–posterior axis), weighting each voxel by its cell count; the kernel was narrower along the anterior–posterior axis to avoid spreading expression into unmeasured tissue between sections. Voxels with a smoothed cell count of at least one were retained as targets for training and evaluation.

### Gene panel and gene groups

For each gene and MRI contrast, we computed the Pearson correlation between expression and MRI intensity over all 831,654 brain voxels containing at least one cell across both hemispheres. Genes were ranked by their largest absolute correlation across the six contrasts, and the top 20 formed a locked panel shared across both reciprocal folds (Table 1; Supplementary Table S1). Each gene was assigned to a group based on the contrast and sign of its strongest correlation: white-matter-associated if positively correlated with MTR or FA, gray-matter-associated if positively correlated with T2w or negatively correlated with FA, and other otherwise.

### Data split

We divided the anterior–posterior brain extent covered by the MERFISH sections (CCFv3 coronal slices 4–255; 252 slices) into five contiguous blocks and held out the middle third of each block (17 slices, 0.85 mm) in both hemispheres (Fig. 1c). Five buffer slices (0.25 mm) flanking each held-out slab were excluded from training, preventing overlap of both the nine-slice MRI input windows (± 4 slices) and the smoothed expression targets with the held-out slabs, leaving 117 non-held-out slices per hemisphere. To separate the left and right hemispheres, we also excluded a nine-voxel midline band (0.45 mm) from both training and evaluation. Within the 117 non-held-out slices of the training hemisphere, 12 contiguous slices (∼10%) were reserved for early-stopping validation, separated from the remaining 103 training slices by a two-slice gap (Fig. 1c). We trained each model on one hemisphere and evaluated it on the five held-out slabs of the opposite hemisphere (85 test slices per direction), ensuring that test voxels shared neither hemisphere nor anterior–posterior position with the training data.

Predictions from both reciprocal folds (left-to-right and right-to-left) were pooled for evaluation.

### Models

The predictor was a 2.5D U-Net^20^ of depth two with 3 × 3 convolutions, group normalization, ReLU activations, dropout (0.05), and 48, 96, and 192 channels per level. Each input consisted of a target coronal slice together with four adjacent slices on each side, yielding 54 input channels (6 contrasts × 9 slices) for two-dimensional convolutions. Each contrast was z-scored using the mean and standard deviation over brain voxels of the training hemisphere on the training slices. Voxels outside the hemisphere being trained on or predicted were set to zero, keeping each hemisphere in its native CCFv3 coordinates, so that a network never saw both hemispheres simultaneously. The output was one expression map per gene for the central slice. Through the convolutional layers, each output voxel depends on a 44 × 44-voxel (2.2 × 2.2 mm) in-plane window across the nine input slices, while group normalization incorporates statistics computed across the full slice.

Models were trained with AdamW (learning rate 3 × 10^−4^, weight decay 10^−4^, batch size 8 slices) to minimize mean squared error over target voxels, weighting each gene by the inverse variance of its training targets. Training slices were augmented with random rotation (up to 12°), scaling (up to 10%), translation (up to 6%), elastic deformation, multiplicative and additive intensity bias, Gaussian noise, and left–right flips (probability 0.5). Each network was trained for up to 250 epochs (∼3,250 optimizer steps), with early stopping if validation loss did not improve for 62 epochs, retaining the weights with the lowest validation loss. Sensitivity to training length (120 and 300 epochs) was evaluated on the 20-gene panel (Supplementary Table S2).

The main 20-gene model was an ensemble averaging five networks trained with different random seeds. The same training protocol was used for a five-network joint ensemble predicting all 500 genes and for single-gene U-Nets (one per gene, seed 0), which were compared against the seed-0 member of the joint ensemble. To quantify how much in-plane context the networks require, we trained the same architecture on the 20-gene panel using square input windows instead of full slices, with widths of 8, 14, 24, 44, 84, or 124 voxels (0.4 to 6.2 mm). Because standard convolutions reach 44 voxels, all convolutions for the 84- and 124-voxel windows used dilation rates of 2 and 3, respectively, extending the receptive field across the full window without adding parameters while sampling the input more sparsely. For each window width, a single network (seed 0) was trained with the main epoch budget and per-window normalization, predicting each test voxel from a window centered on it (unlike full-slice inference, which additionally incorporates brain-boundary zero-padding cues and whole-slice group-normalization statistics, accounting for the slight difference between the 44-voxel window at *r* = 0.717 and the full-slice seed-0 model at *r* = 0.734).

### Baseline and references

Ridge regression was fitted on the training voxels, with the regularization strength selected by leave-one-out cross-validation over 50 values from 10^−2^ to 10^6^. Inputs were either the six MRI contrasts alone or the six contrasts plus 18 local texture features (Gaussian gradient magnitude with *σ* = 1 voxel, Laplacian, and local standard deviation within a 3 × 3 × 3 neighborhood for each contrast), standardized on the training voxels.

As an MRI-free anatomical reference, we computed a region mean from the CCFv3 annotation. CCFv3 structures were delineated on an average template of 1,675 mice using multimodal reference data, including histological stains, transgene expression, connectivity, and in situ hybridization gene-expression data from the Allen Mouse Brain Atlas^9,14^. We used the finest level of the 2017 annotation at 50 µm resolution (670 structures). For each gene, each test voxel was assigned the mean measured expression of training voxels in the same structure, where training voxels comprised all target voxels in the training hemisphere across the 117 non-held-out slices (including the 12 validation slices and 2 gap slices, whereas the U-Net was trained on the remaining 103 slices). Across the two training directions, test voxels fell in 449 and 437 structures, respectively, of which 75 and 69 contained no training voxels (6.3% and 7.6% of test voxels); these voxels were assigned the mean of the nearest ancestor structure containing training voxels. For comparison, a coarse region mean used 15 classes: the 14 major CCFv3 divisions (isocortex, olfactory areas, hippocampal formation, cortical subplate, striatum, pallidum, thalamus, hypothalamus, midbrain, pons, medulla, cerebellum, fiber tracts, and ventricular systems) plus one class for voxels outside them.

### Evaluation and statistics

For each gene, predicted and measured expression were compared over all 317,786 test voxels, pooled across both training directions, using Pearson correlation (*r*) and the coefficient of determination (*R*^2^). Summary values are means across genes, and model differences were computed gene by gene on the same voxels. To isolate variation not explained by anatomical parcellation, we repeated the comparison on the test voxels inside the CCFv3 fiber-tracts division (31,698 voxels across 58 fine structures). Within these voxels, we also subtracted the mean of each fine structure in each hemisphere from both measured and predicted expression, and computed Pearson correlations on the residuals pooled across structures. Because neighboring voxels are spatially correlated, confidence intervals were estimated using a block bootstrap: in each of 10,000 resamples, the 10 test slabs (5 per direction) were drawn with replacement and all statistics were recomputed. Because simple percentile intervals can be biased with few blocks, we report 95% bias-corrected and accelerated (BCa) intervals^21^, which adjust for bias and skewness in the bootstrap distribution.

### Software

Analyses were performed using Python 3.11, PyTorch 2.11, NumPy 2.3, scikit-learn 1.8, and ANTsPy 0.6.3. Models were trained on NVIDIA RTX PRO 6000 GPUs.

### Use of AI tools

The authors used Claude and Gemini to assist with writing and debugging analysis code and with checking the grammar and formatting of the manuscript. All AI-assisted code and text were reviewed and validated by the authors, who take full responsibility for the content of this publication.

## Data availability

No new datasets were generated in this study; all analyses used publicly available data. The MERFISH spatial transcriptomics data (specimen C57BL6J-638850) are available through the Allen Brain Cell Atlas (https://alleninstitute.github.io/abc_atlas_access/)^1^. The six P56 MRI templates are available from the DevCCF release (https://doi.org/10.6084/m9.figshare.26377171)^13^. The Allen CCFv3 anatomical template and 2017 annotation are available through the Allen Brain Map portal (https://atlas.brain-map.org/)^14^.

## Code availability

All code for registration, target construction, model training, evaluation, and figure generation is publicly available at https://github.com/xbh0403/MRI_TO_ST.

## Author contributions

M.N. conceived the study. M.N., B.X., and Y.J. developed the methodology. B.X., Y.J., N.K., and F.K. performed the data analysis. D.B.B. and I.A.S. contributed to discussions of the study and results. B.X. and M.N. wrote the original draft. M.N. supervised the project. All authors reviewed and edited the manuscript.

