## Supplementary Information for "Multi-parametric MRI encodes signals that predict spatial gene expression in the mouse brain"

*Corresponding author: Marc Niethammer (mniethammer@ucsd.edu)


---

#### Contents


- Supplementary Figure S1 (pages 2–3): Measured and predicted expression of all 20 panel genes on the test set.
- Supplementary Table S1 (page 4): The 20-gene panel and voxel-wise correlations across the six MRI contrasts.
- Supplementary Table S2 (page 4): Sensitivity of 20-gene U-Net test accuracy to training epoch budget.

### Supplementary Figure

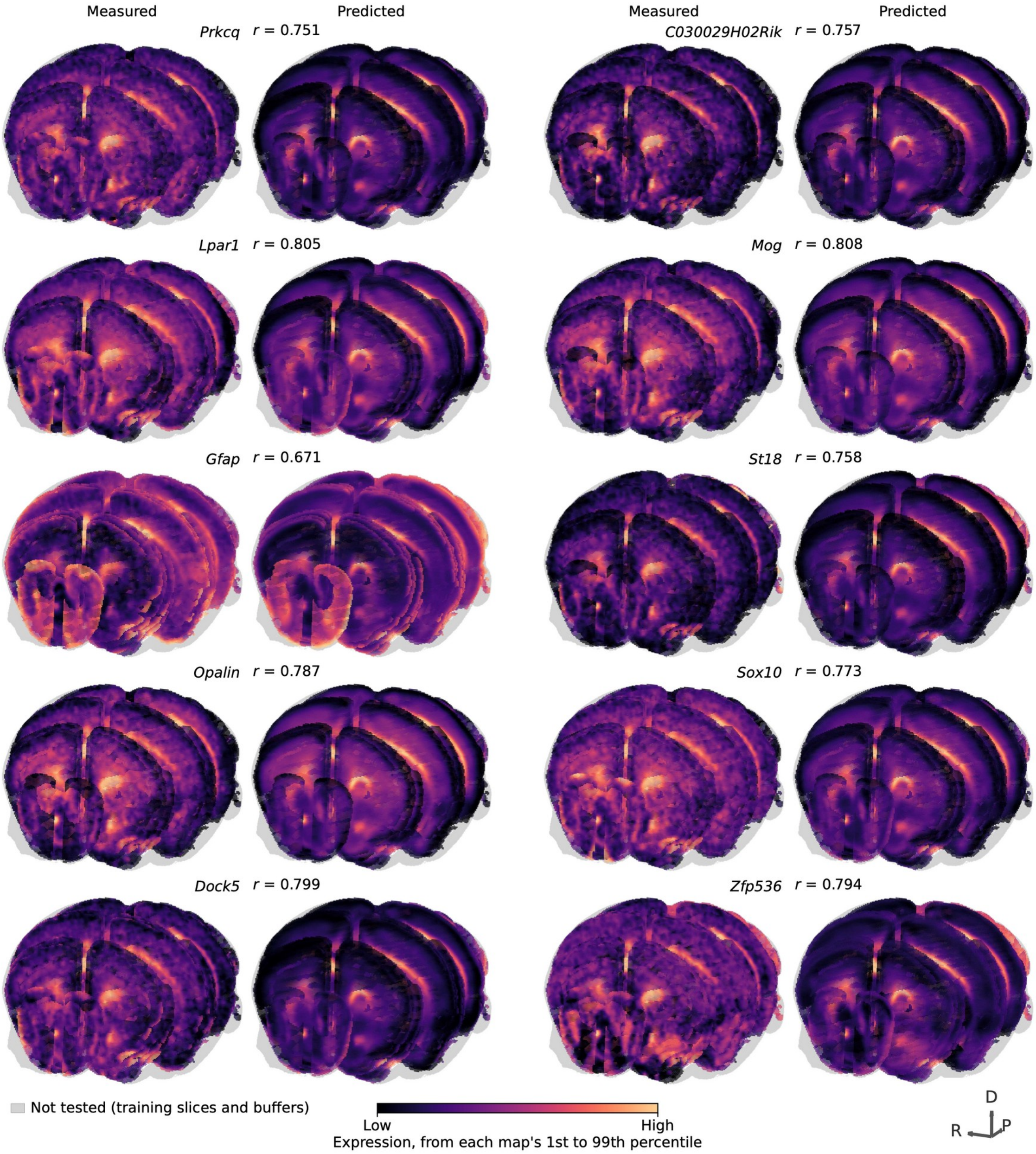



**Supplementary Figure S1 (page 1 of 2)** | White-matter-associated panel genes (*Prkcq*, *C030029H02Rik*, *Lpar1*, *Mog*, *Gfap*, *St18*, *Opalin*, *Sox10*, *Dock5*, and *Zfp536*); continued on next page.

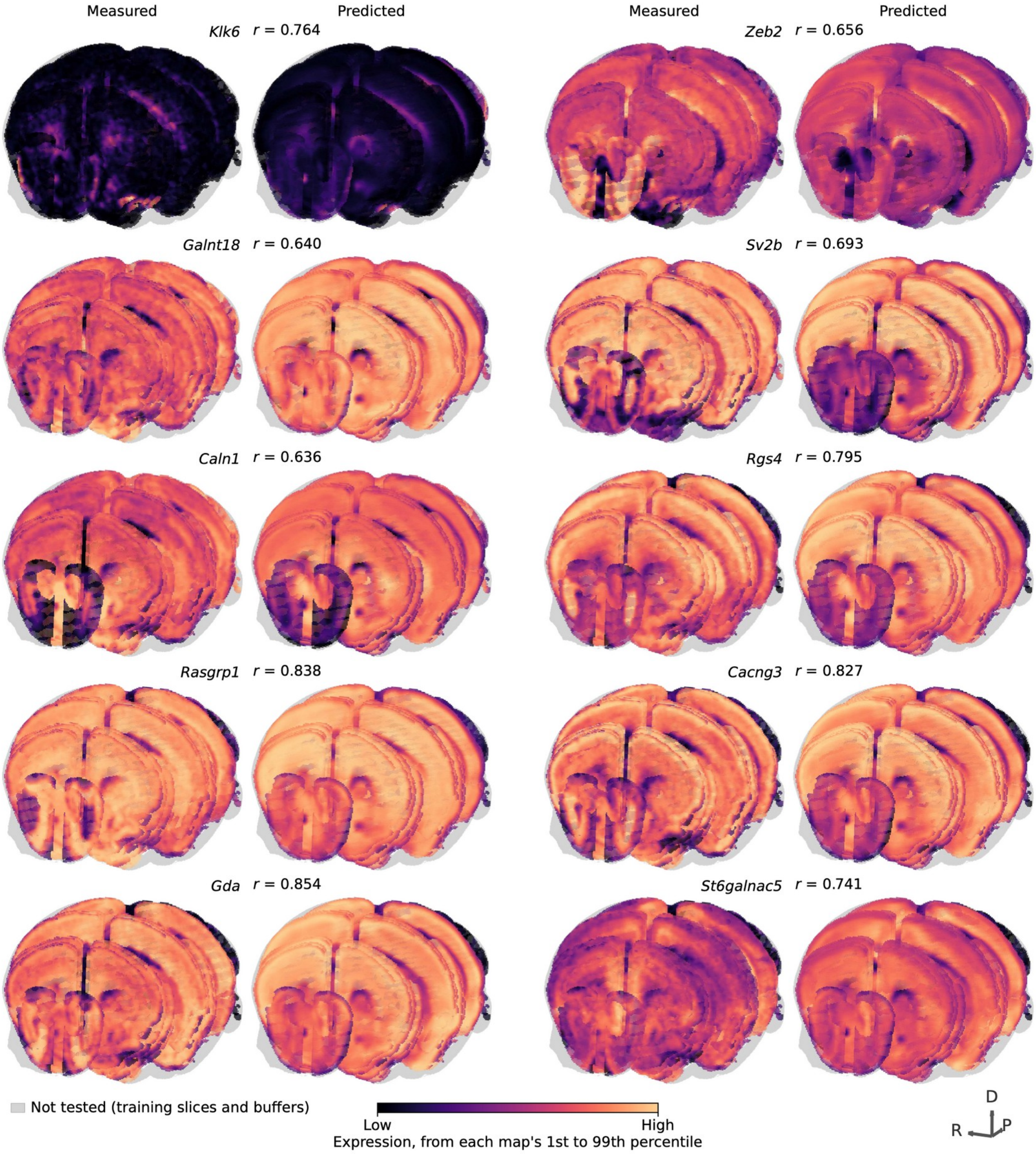



**Supplementary Figure S1 | Measured and predicted expression of all 20 panel genes on the test set.** Same oblique anterior–dorsal–right view as Fig. 2a across all test voxels for all 20 panel genes: white-matter-associated genes span page 1 and row 1 of page 2 ($n = 12$), followed by gray-matter-associated genes in rows 2–5 of page 2 ($n = 8$). Held-out slabs of each hemisphere are predicted from the six MRI contrasts by the five-seed 20-gene U-Net ensemble trained on the opposite hemisphere (light gray, non-test slices and buffers). Colors span each map’s own 1st to 99th percentile to compare spatial patterns (unrescaled $R^2$ values are reported in Table 1). Values beside each gene show Pearson $r$, pooled over both training directions. D, dorsal; P, posterior; R, right.

### Supplementary Tables

**Supplementary Table S1** | **The 20-gene panel.**

| Rank | Gene | T2w | ADC | DWI | FA | MTR | A0 | Group |
|---|---|---|---|---|---|---|---|---|
| 1 | *Mog* | −0.137 | −0.153 | 0.120 | 0.263 | **0.286** | −0.013 | white |
| 2 | *Lpar1* | −0.197 | −0.228 | 0.077 | **0.274** | 0.209 | −0.093 | white |
| 3 | *Opalin* | −0.081 | −0.139 | 0.145 | 0.229 | **0.267** | 0.021 | white |
| 4 | *Gfap* | −0.201 | −0.241 | −0.011 | **0.260** | 0.023 | −0.182 | white |
| 5 | *Dock5* | −0.215 | −0.195 | 0.027 | **0.247** | 0.192 | −0.117 | white |
| 6 | *Cacng3* | **0.242** | 0.159 | 0.047 | −0.198 | −0.075 | 0.163 | gray |
| 7 | *Sox10* | −0.134 | −0.157 | 0.096 | 0.234 | **0.240** | −0.033 | white |
| 8 | *St18* | −0.119 | −0.135 | 0.104 | **0.237** | 0.218 | −0.015 | white |
| 9 | *Caln1* | 0.186 | 0.204 | 0.019 | **−0.226** | −0.037 | 0.163 | gray |
| 10 | *C030029H02Rik* | −0.086 | −0.135 | 0.125 | 0.208 | **0.225** | 0.002 | white |
| 11 | *Prkcq* | −0.089 | −0.143 | 0.118 | **0.224** | 0.207 | −0.013 | white |
| 12 | *Gda* | **0.222** | 0.140 | 0.025 | −0.147 | −0.086 | 0.134 | gray |
| 13 | *Rasgrp1* | **0.220** | 0.168 | 0.018 | −0.150 | −0.058 | 0.149 | gray |
| 14 | *Sv2b* | **0.217** | 0.211 | 0.021 | −0.203 | −0.061 | 0.174 | gray |
| 15 | *Zfp536* | −0.136 | −0.146 | 0.072 | **0.214** | 0.163 | −0.051 | white |
| 16 | *Zeb2* | −0.062 | −0.098 | 0.070 | **0.208** | 0.145 | −0.020 | white |
| 17 | *Klk6* | −0.178 | −0.103 | 0.004 | **0.203** | 0.186 | −0.078 | white |
| 18 | *St6galnac5* | **0.199** | 0.146 | 0.007 | −0.163 | −0.071 | 0.128 | gray |
| 19 | *Rgs4* | **0.198** | 0.188 | 0.009 | −0.182 | −0.042 | 0.147 | gray |
| 20 | *Galnt18* | 0.175 | 0.168 | −0.006 | **−0.197** | −0.092 | 0.126 | gray |

Pearson $r$ between each gene’s expression and each of the six MRI contrasts across all 831,654 brain voxels containing at least one cell across both hemispheres. Genes were ranked by their largest absolute correlation over the six contrasts (bold), and the 20 highest-ranked genes formed the panel; the next-ranked gene, *Slit3* ($r = -0.197$ with FA), fell below *Galnt18* only in the fourth decimal. Group: white-matter-associated if the strongest correlation was positive with MTR or FA, gray-matter-associated if positive with T2w or negative with FA (Methods).

**Supplementary Table S2** | **Sensitivity to training epoch budget.**

| Training | U-Net r | U-Net $R^2$ | Δr, all 20 | Δr, white matter | Δr, gray matter |
|---|---|---|---|---|---|
| 120 epochs | 0.745 | 0.548 | 0.010 [−0.012, 0.032] | 0.046 [0.019, 0.068] | −0.045 [−0.073, −0.010] |
| 250 epochs (main) | 0.757 | 0.568 | 0.023 [−0.001, 0.040] | 0.050 [0.023, 0.068] | −0.019 [−0.043, 0.007] |
| 300 epochs | 0.756 | 0.566 | 0.021 [−0.001, 0.039] | 0.050 [0.025, 0.069] | −0.022 [−0.046, 0.003] |

Performance of the 20-gene U-Net ensemble on the test set (held-out slabs of the opposite hemisphere) with maximum training budgets of 120, 250, and 300 epochs (with early stopping; Methods). $\Delta r$: U-Net minus the fine region mean, with 95% BCa block-bootstrap confidence intervals in brackets, over all 20 genes and within the white-matter-associated ($n = 12$) and gray-matter-associated ($n = 8$) groups. The main analyses use a 250-epoch budget.
